# Novel maternal factors that establish heterochromatin across the repetitive genome in *Drosophila* embryos

**DOI:** 10.64898/2026.12.20.775645

**Authors:** Carolus Chan, Kevin Wei, Doris Bachtrog

## Abstract

Constitutive heterochromatin silences repetitive DNA, but the factors that determine where these domains form and how they expand across the genome are still poorly defined. Early *Drosophila melanogaster* embryogenesis provides a developmental window in which H3K9me3-rich heterochromatin emerges from a largely naive chromatin state. We combined maternal RNAi with spike-in-normalized H3K9me3 ChIP-seq of single embryos to screen 24 maternally deposited candidate genes. In wildtype embryos, H3K9me3 enrichment at the syncytial blastoderm stage (Bownes stage 4) is sparse and focal; by the cellular blastoderm stage (stage 5), numerous broad heterochromatic domains have formed. Most knockdowns had little effect on this transition, but depleting *piwi, HP1a, bonus* (*bon*), *ADD1* or *small ovary* (*sov*) reduced the developmental gain of H3K9me3. The strongest knockdowns left stage 5 embryos with substantially fewer and narrower H3K9me3 peaks, while localized enrichment was often retained near wildtype peak centers, a pattern consistent with impaired spreading or maturation of heterochromatic domains. Bon and ADD1 are physically connected to the HP1a interaction network in *Drosophila* and are related to the mammalian TIF1/KAP1 and ATRX heterochromatin pathways, respectively, while *sov* promotes HP1a recruitment to chromatin downstream of the piRNA pathway. These results identify a maternal network of HP1a-associated factors required for the normal developmental acquisition of broad embryonic heterochromatin.

## Introduction

Constitutive heterochromatin packages repeat-rich regions of the genome into a compact chromatin state that limits transcription and promotes chromosome stability. In *Drosophila melanogaster*, the pericentromeric regions, the dot chromosome and the Y chromosome are rich in transposable elements (TEs) and satellite DNA. These regions take on a heterochromatic state marked by high levels of H3K9 methylation and Heterochromatin Protein 1a (HP1a) (Hoskins et al. 2002; Elgin and Reuter 2013). A defining feature of heterochromatin is the positive feedback between H3K9 methylation and HP1a: HP1 binds methylated H3K9, and its interactions with H3K9 methyltransferases can promote methylation of nearby nucleosomes (Bannister et al. 2001; Elgin and Reuter 2013). This loop explains how heterochromatin can spread and persist once it has formed. However, it does not explain how specific regions are destined to become heterochromatic in the first place.

Small-RNA pathways provide one source of sequence specificity. Maternally inherited piRNAs carry information about TEs across generations, and *Piwi*-dependent targeting can promote transcriptional repression and repressive chromatin at homologous elements (Brennecke et al. 2008; Sentmanat and Elgin 2012; Sienski et al. 2012). Maternal depletion of *Piwi* also compromises heterochromatin-dependent silencing in the embryo (Gu and Elgin 2013). Yet *Piwi*-dependent effects vary considerably among transposable elements, suggesting that RNA-guided targeting cannot be the only route by which heterochromatic identity is established. Consistent with this idea, biochemical and genetic screens have identified many *HP1a*-associated proteins with restricted localization or nonuniform effects across heterochromatin (Swenson et al. 2016). The repetitive genome may therefore be assembled by a heterogeneous network of factors rather than by a single universal targeting pathway.

Early embryogenesis provides a useful developmental window to distinguish factors involved in heterochromatin establishment from those required mainly for later maintenance. In the Bownes staging system of *Drosophila* development, stage 4 corresponds to the syncytial blastoderm, whereas stage 5 encompasses cellularization (Bownes 1975). Heterochromatin emerges rapidly across this transition, and H3K9me2/3 accumulates as embryos progress towards and through cellularization (Yuan and O’Farrell 2016; Wei et al. 2021). This interval overlaps the maternal-to-zygotic transition, when widespread zygotic transcription and large-scale chromatin organization are being established (Li et al. 2014; Hug et al. 2017). The early embryo is therefore heavily dependent on maternally supplied RNAs and proteins at precisely the time when repetitive regions first acquire stable chromatin identities. Directly profiling H3K9me3 across this transition provides a way to identify maternal factors required for the normal developmental establishment of heterochromatin.

Here, we combined female germline RNAi with quantitative H3K9me3 ChIP-seq of individual early *D. melanogaster* embryos to identify maternally deposited factors required for heterochromatin establishment. We depleted 24 candidate genes with *nanos*-GAL4-driven shRNAs and profiled heterochromatin in staged embryos using an internal chromatin spike-in for sample-to-sample normalization (Bonhoure et al. 2014; Brind’Amour et al. 2015). By comparing stage-5 knockdowns with the wildtype stage-4-to-stage-5 transition, we asked whether individual perturbations disturb the developmental acquisition of H3K9me3 and whether their effects differ across genomic regions and repeat families. The screen recovers the known heterochromatin regulators *HP1a, piwi* and *sov*, and identifies *bon* and *ADD1* as candidate maternal regulators of heterochromatin establishment. In each case the H3K9me3 domains that remain are fewer and narrower than in control embryos, suggesting that several maternal factors are required for efficient spreading or maturation of heterochromatin after its initial recruitment. Bon and ADD1 have clear evolutionary links to mammalian heterochromatin pathways, suggesting that some organizational features of repeat-induced silencing are deeply conserved.

## Results

### H3K9me3 is rapidly established over repetitive DNA during the stage 4-to-stage 5 transition

To define the developmental transition used in our maternal-depletion screen, and to test whether the *nanos*-GAL4 driver background itself alters heterochromatin formation, we compared genome-wide H3K9me3 profiles in replicate individual *Canton-S* and *nanos*-GAL4 control embryos at Bownes stages 4 and 5. At stage 4, both control genotypes showed relatively low H3K9me3 enrichment across the major chromosomes, with only limited focal enrichment (**Fig. 1A**). By stage 5, prominent H3K9me3 domains had emerged near the pericentromeric regions of chromosomes 2 and 3 and the X, and across chromosome 4 and the Y chromosome (**Fig. 1A**). These domains coincided with regions enriched for TEs and other repetitive DNA. *Canton-S* and *nanos*-GAL4 embryos showed highly similar chromosomal distributions of H3K9me3 at both stages, indicating that the driver background does not substantially perturb the normal developmental transition.

**Figure 1.**
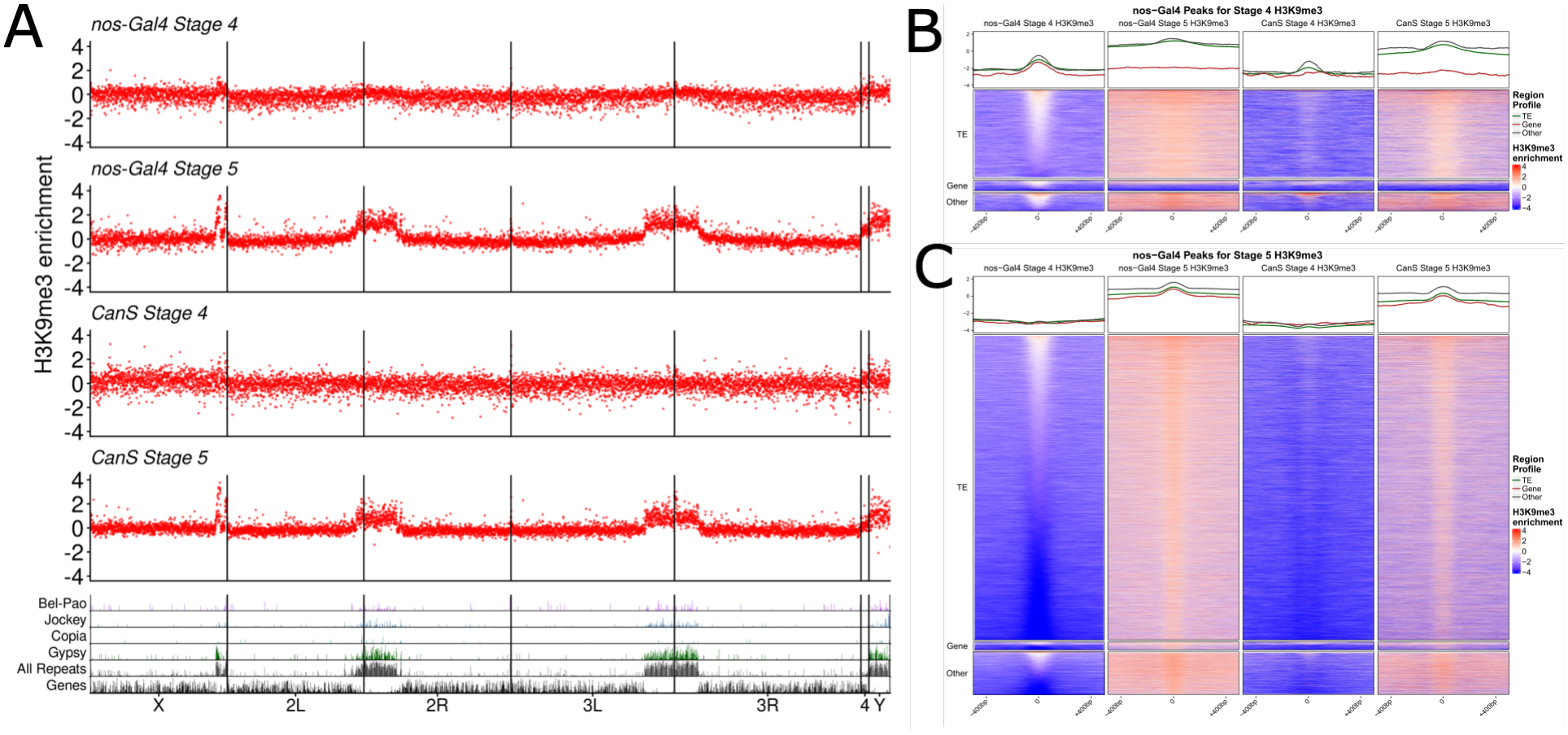
H3K9me3-rich heterochromatin is established rapidly between Bownes stages 4 and 5. (A) Genome-wide H3K9me3 enrichment across the major chromosome arms in *nanos*-GAL4 and Canton-S control embryos at stage 4 and stage 5. Each point is a genomic window [of 20-kb]; transposable-element family, total repeat and gene annotation tracks are shown below. Broad H3K9me3 domains over pericentromeric and repeat-rich regions are evident at stage 5 but not at stage 4. (B) H3K9me3 enrichment in control embryos of both genotypes at stages 4 and 5, centered on the 5,818 peaks called in stage-4 *nanos*-GAL4 embryos. Peaks are grouped by overlap with transposable elements, genes, or other genomic regions; average profiles are shown above the heatmaps. (C) As in (B), centered on the 40,204 peaks called in stage-5 *nanos*-GAL4 embryos, showing the developmental acquisition and expansion of H3K9me3.

We first examined H3K9me3 enrichment around H3K9me3 peaks identified in the stage 4 *nanos*-GAL4 embryos. At stage 4, we identified 5,818 H3K9me3 peaks, and these regions were characterized by narrow, focal peaks in both Canton-S and *nanos*-GAL4 embryos (**Fig. 1B**). By stage 5, H3K9me3 enrichment around these peaks increased substantially and extended into the surrounding sequences. Thus, most of the H3K9me3-marked regions detected at stage 4 persisted into stage 5 and became embedded within broader domains of heterochromatin enrichment. These patterns suggest that a relatively small number of focal H3K9me3 sites are already present at stage 4 and may represent early nucleation sites that subsequently mature or spread during cellularization.

We next examined H3K9me3 enrichment around the 40,204 H3K9me3 peaks defined in stage-5 *nanos*-GAL4 embryos. When these same genomic positions were evaluated in stage 4 embryos, most showed little enrichment, with only a subset displaying narrow focal signal near the future stage-5 peak center (**Fig. 1C**). By stage 5, H3K9me3 increased strongly at these loci and extended into the surrounding sequence, particularly for peaks associated with TEs and other non-genic regions (**Fig. 1C**). Thus, the stage-4-to-stage-5 transition involves both the appearance of H3K9me3 at many loci that are not detectably marked at stage 4 and the expansion of enrichment around sites with pre-existing focal signal.

Together, these profiles define a rapid developmental transition from a largely H3K9me3-poor syncytial blastoderm with few sharply defined H3K9me3 peaks to a cellular blastoderm containing broad, repeat-rich heterochromatic domains. They also establish stage-4 and stage-5 *nanos*-GAL4 embryos as appropriate reference states for identifying maternal perturbations that delay or disrupt the normal acquisition of embryonic heterochromatin.

### Maternal RNAi screen identifies regulators of the developmental acquisition of H3K9me3

To identify maternally supplied factors required for heterochromatin establishment, we depleted 24 candidate genes in the female germline using *nanos*-GAL4-driven shRNAs (**Suppl. Table 1**). Females carrying both *nanos*-GAL4 and the corresponding *UAS*-shRNA were crossed to *Canton-S* males, and stage-5 embryos were collected. H3K9me3 was profiled at individual embryos by ChIP-seq in biological triplicate, using an internal spike-in for quantitative normalization (**Fig. 2A**).

**Figure 2.**
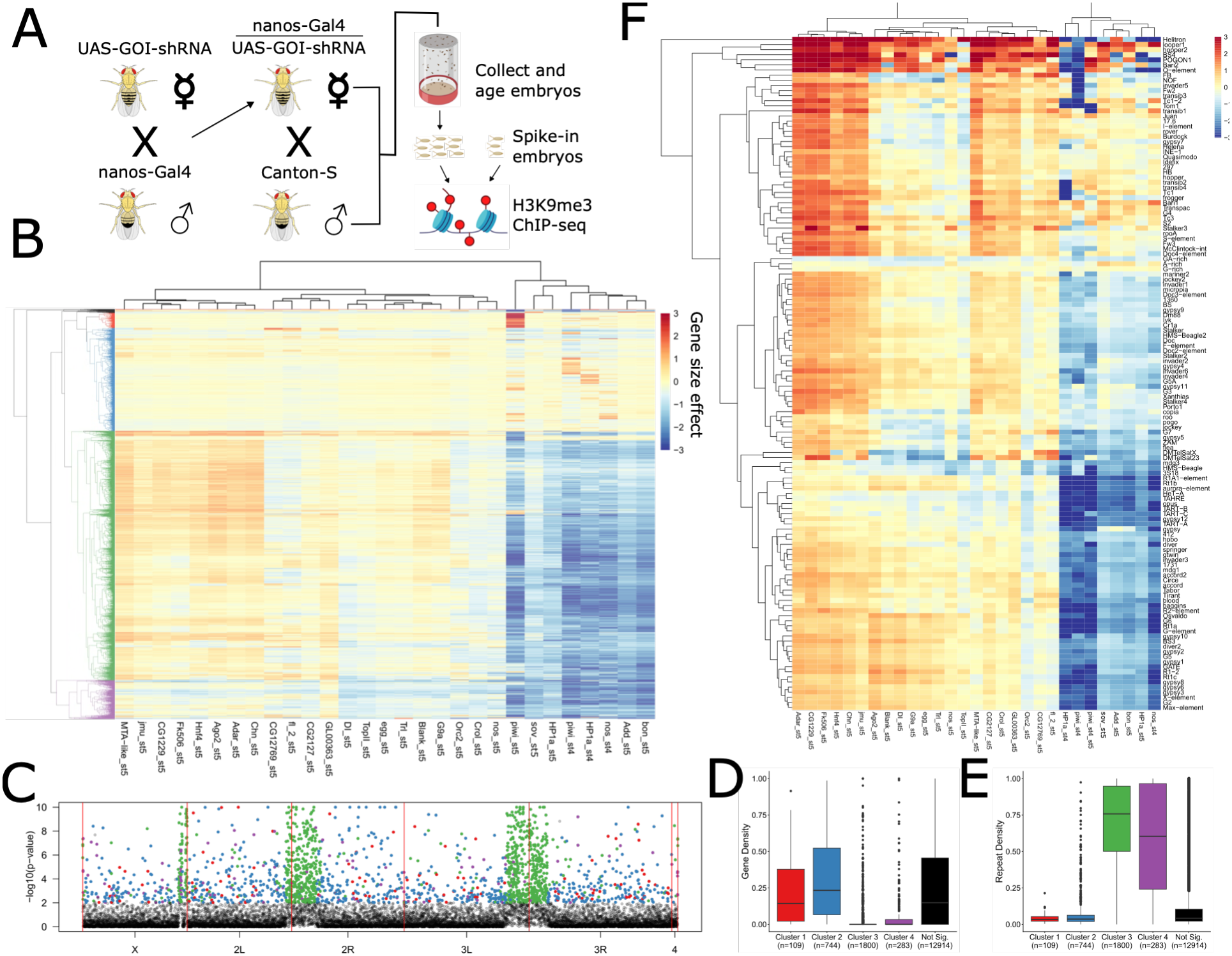
Maternal RNAi screen identifies regulators of embryonic H3K9me3 establishment. (A) Maternal knockdown and embryo ChIP-seq workflow. UAS-”gene of interest”-shRNA females were crossed to *nanos*-GAL4 males to generate females expressing the shRNA in the germline; these females were crossed to Canton-S males, stage-4 or stage-5 embryos were collected, and H3K9me3 was profiled by spike-in-normalized ChIP-seq in biological triplicate. (B) Heatmap of knockdown effect sizes on H3K9me3 enrichment across genomic windows. For each window, an ANOVA model accounting for embryo sex and sequencing coverage was used to estimate the effect of gene depletion. Columns show knockdown genotype and developmental stage; genomic windows and samples are hierarchically clustered, and the four window clusters referred to in the text are indicated by the row colors at left. (C) Genotype-test P values for each genomic window plotted at the window’s chromosomal position. Colors correspond to the four clusters in (B); windows without a significant genotype effect are shown in black. (D) Gene density and (E) repeat density for windows in each of the four clusters and for windows without a significant genotype effect. Boxplots show the median and interquartile range; the number of windows in each group is given below. (F) Heatmap of knockdown effects on H3K9me3 enrichment over individual transposable-element families. Negative values indicate reduced H3K9me3 relative to the model expectation. TE families and samples are hierarchically clustered.

We first estimated the effect of each maternal knockdown on H3K9me3 enrichment across genomic windows using an ANOVA framework that accounted for embryo sex and sequencing coverage (**Fig. 2B**). Most stage-5 knockdowns produced relatively modest effects on heterochromatin enrichment and clustered with stage-5 control embryos. In contrast, depletion of *piwi, HP1a, bon* and *ADD1* caused broad reductions in H3K9me3, while *sov* produced a less severe but reproducible decrease. The H3K9me3 profiles for these genes shifted toward the stage-4 state rather than clustering with stage-5 controls (**Fig. 2B**). *piwi* and *HP1a* serve here as positive controls: maternal Piwi depletion is already known to compromise heterochromatin-dependent silencing in the embryo (Gu and Elgin 2013), and HP1a is the defining structural component of the pathway (Zenk et al. 2021).

The genomic windows affected by maternal depletion were not distributed uniformly across the genome. Significant windows were concentrated in discrete chromosomal regions and could be partitioned into four groups based on their H3K9me3 response profiles across the RNAi genotypes (**Fig. 2B,C**). These groups differed substantially in gene density and in TE density (**Fig. 2D,E**), and windows showing significant genotype effects were generally more repeat-rich than windows without a significant effect (**Fig. 2E**). Thus, the maternal factors identified by the screen preferentially affect repeat-rich regions of the genome, but different classes of heterochromatic sequence show distinct dependencies on these factors.

We next quantified knockdown effects over individual TE families (**Fig. 2F**). The strongest heterochromatin-defective genotypes again showed widespread heterochromatin depletion, but the magnitude varied among repeat families: some TEs showed strong reductions across several knockdowns, whereas others retained substantially more H3K9me3. The response profiles of *HP1a, bon, ADD1* and *sov* were also not identical, with *sov* showing the least severe loss of H3K9me3.

### Representative knockdowns reduce H3K9me3 across repeat-rich genomic regions and transposable elements

To visualize how these knockdowns alter the genome-wide organization of heterochromatin, we examined H3K9me3 profiles in stage-5 knockdowns (**Fig. 3**). In *nanos*-GAL4 controls, H3K9me3 enrichment was concentrated in broad domains near repeat-rich and pericentromeric regions of the major chromosome arms (**Fig. 1A, 3A**). Consistent with its well-established role in heterochromatin formation, *HP1a* depletion strongly reduced H3K9me3 domains across the genome. *ADD1* and *bon* knockdowns showed similarly widespread reductions, whereas *sov* depletion produced a milder phenotype in which broad enrichment remained visible at several heterochromatic regions but was reduced relative to control. The maternal piwi phenotype is investigated further in a separate study (Chan et al. 2026).

**Figure 3.**
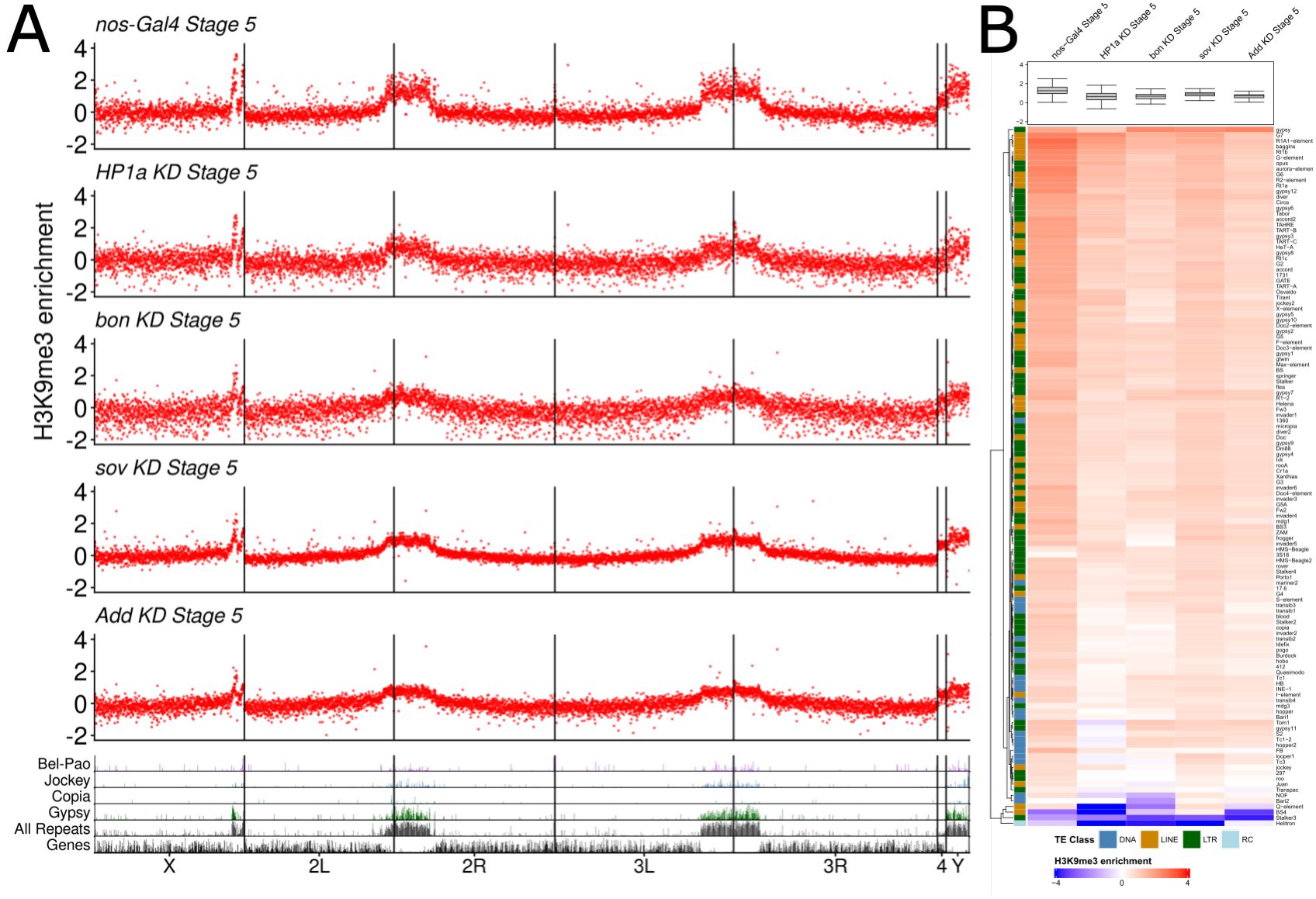
Representative knockdowns reduce H3K9me3 at repeat-rich genomic regions and transposable elements. (A) Genome-wide H3K9me3 enrichment in 20-kb windows across the major chromosome arms in stage-5 *nanos*-GAL4 control embryos and in *HP1a, bon, sov* and *ADD1* knockdown embryos. Transposable-element family, total repeat and gene annotation tracks are shown below. (B) H3K9me3 enrichment over individual transposable-element families in the same five genotypes. TE-class annotations are shown at left, and boxplots above summarize the distribution of TE-family H3K9me3 enrichment for each genotype.

The same nonuniform response was apparent across TE families (**Fig. 3B**). Many TEs were strongly enriched for H3K9me3 in control embryos and showed lower heterochromatin levels after knockdown, but the magnitude of the decrease differed among both TE families and genotypes. The distribution of TE-family enrichment was shifted downward in the knockdowns, while individual elements retained markedly different levels of H3K9me3. Thus, the genome-wide reduction in heterochromatin is not simply a uniform loss of H3K9me3. Instead, different repetitive sequences retain distinct capacities to acquire or stabilize heterochromatin when individual maternal regulators are depleted.

### Knockdowns produce fewer and narrower H3K9me3 domains

The reduction in H3K9me3 could reflect failure to recruit the mark to its normal sites, impaired spreading or stabilization after recruitment, or both. To distinguish these possibilities, we examined H3K9me3 signal surrounding peaks defined in stage-5 nanos-GAL4 control embryos (**Fig. 4A**). Control peaks showed strong central enrichment accompanied by substantial H3K9me3 in the surrounding sequence. In *HP1a, bon*, and *ADD1* knockdowns, overall enrichment was strongly reduced. Yet, a narrow residual signal was often retained in these knockdowns near the centers of control-defined peaks while much of the flanking H3K9me3 enrichment was lost. Knockdown of *sov* produced an intermediate pattern, retaining more H3K9me3 around control peaks than the other knockdowns. The persistence of localized signal at a subset of peak centers suggests that initial H3K9 methylation can still occur at some sites even when broad heterochromatin formation is compromised.

**Figure 4.**
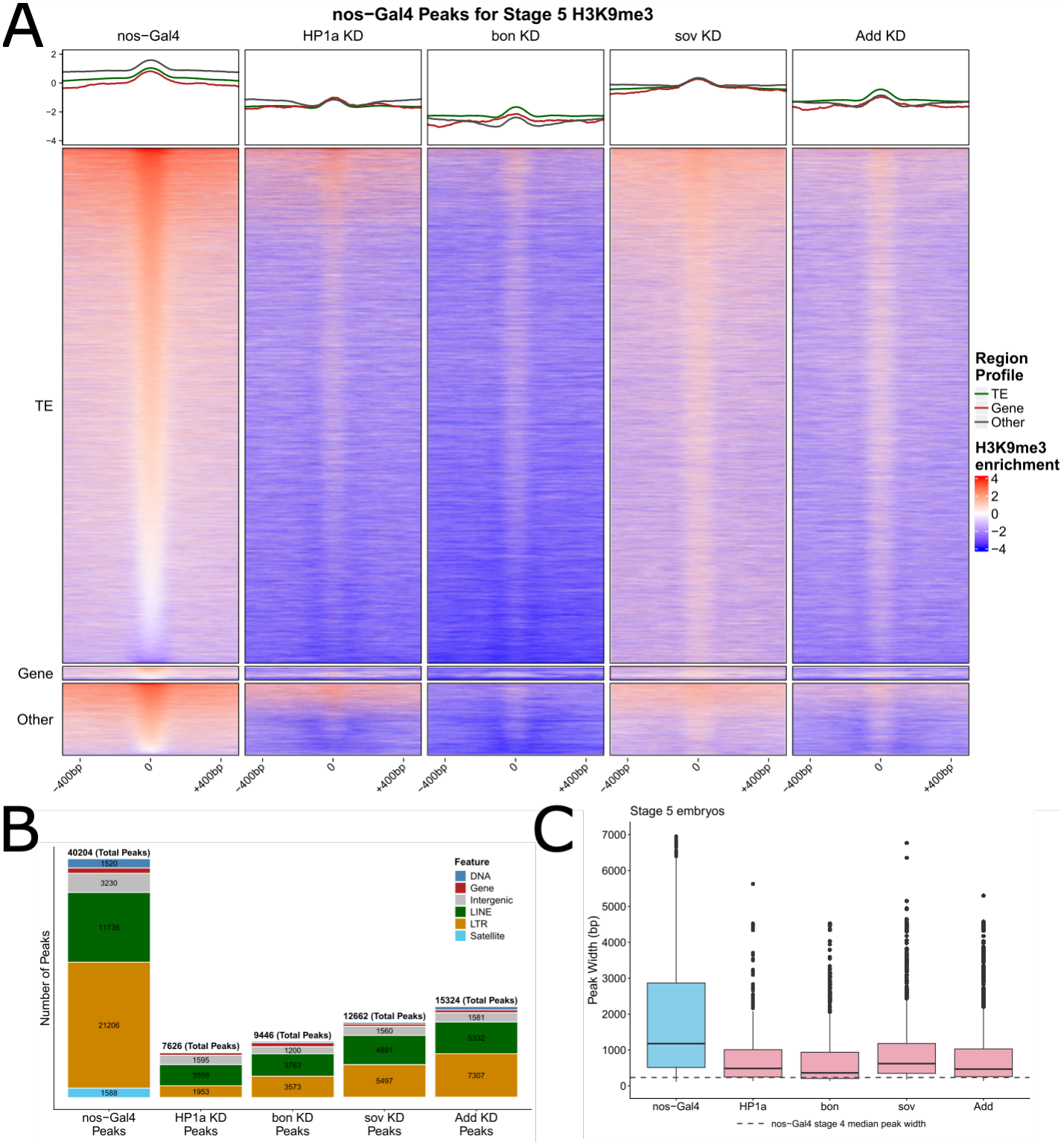
Knockdowns produce fewer and narrower H3K9me3 domains. (A) H3K9me3 enrichment centered on the 40,204 peaks identified in stage-5 *nanos*-GAL4 control embryos, shown for control and knockdown genotypes. Peaks are grouped by overlap with transposable elements, genes, or other genomic regions; average profiles are shown above the heatmaps. (B) Number of H3K9me3 peaks called in each genotype, partitioned by genomic feature class (DNA transposons, LINEs, LTR retrotransposons, satellites, genes and intergenic regions). Totals are given above each bar. (C) Distribution of H3K9me3 peak widths in control and knockdown embryos. The dashed line marks the median peak width of stage-4 *nanos*-GAL4 embryos.

Peak calling independently revealed a large reduction in the number of H3K9me3-enriched regions **(Fig. 4B)**. Stage-5 controls contained 40,204 H3K9me3 peaks, compared with 7,626 peaks after *HP1a* depletion, 9,446 after *bon* depletion, 12,662 after *sov* depletion and 15,324 after *ADD1* depletion. The peaks that remained after knockdown were also substantially narrower than control peaks **(Fig. 4C)**. Together with the retention of localized H3K9me3 at some peak centers, this reduction in peak width is consistent with a defect in spreading or stabilization of H3K9me3 in surrounding chromatin. *HP1a, bon, sov*, and *ADD1* differ in the severity of this phenotype, but each contributes to formation of the broad H3K9me3 domains characteristic of wildtype stage-5 embryonic heterochromatin.

## Discussion

Heterochromatin is assembled rapidly during early *Drosophila* embryogenesis, yet the machinery that converts repeat-rich DNA into broad H3K9me3 domains is only partly defined. Our profiles show that this transition occurs between Bownes stages 4 and 5: stage-4 embryos contain few narrow H3K9me3 peaks, whereas stage-5 embryos show extensive enrichment across pericentromeric and other repeat-rich regions. Our knockdown screen identifies a small subset of maternal factors required for this transition. *HP1a* and *piwi* behave as expected positive controls, *bon* and *ADD1* emerge as strong regulators, and *sov* produces an intermediate phenotype.

One of the strongest new regulators is *bonus*, the single *Drosophila* member of the TIF1/TRIM family. *Bon* associates with chromatin and modifies position-effect variegation (Beckstead et al. 2001; Beckstead et al. 2005), and in the ovarian germline it associates with SetDB1 and the NuRD complex, where tethering *bon* to a reporter promotes local H3K9me3 deposition and silencing (Godneeva et al. 2023). Among mammalian TIF1 proteins, KAP1 (TRIM28) is the closest functional counterpart to Bonus. KRAB zinc-finger proteins recognize specific TE sequences and recruit KAP1, which binds HP1 proteins and recruits NuRD and SETDB1 (Friedman et al. 1996; Nielsen et al. 1999; Schultz et al. 2002; Rowe et al. 2010). This pathway establishes H3K9me3-rich chromatin at endogenous retroviruses and silences them during early mammalian development (Rowe et al. 2010). *Bon* is not a one-to-one KAP1 ortholog, but the loss of embryonic H3K9me3 after *bon* depletion raises the possibility that this chromatin-assembly activity reflects an ancient function of the TIF1 family, with *bon* coupling diverse targeting events to HP1a-dependent assembly.

ADD1 provides a second connection to a conserved pathway. Mammalian ATRX combines an N-terminal ADD domain with a C-terminal SNF2-family ATPase domain; in *Drosophila* these functions are split, with dAtrx/XNP carrying the ATPase domain and dADD1 the ADD domain (Alekseyenko et al. 2014; López-Falcón et al. 2014). dADD1 is enriched in pericentromeric heterochromatin, selectively binds H3K9me2/3-containing chromatin, interacts with HP1a, and suppresses position-effect variegation (Alekseyenko et al. 2014), and the mammalian ATRX ADD domain reads a combinatorial signature of unmethylated H3K4 together with H3K9me2/3 (Eustermann et al. 2011; Iwase et al. 2011)). These properties suggest that ADD1 acts as a reader and amplifier of an initial heterochromatic signal rather than determining where H3K9me3 is first deposited: methylation recruits ADD1, and interactions with HP1a stabilize that association and promote spreading. Our results extend the known role of ADD1 from association with established heterochromatin to a requirement during the interval in which broad domains first emerge.

Sov is a third component of this network. The *small ovary* locus (*sov, CG14438*) encodes an exceptionally large nuclear protein with 21 C2H2 zinc fingers (Benner et al. 2019). Sov associates and colocalizes with HP1a, and its loss disrupts transposon repression, suppresses position-effect variegation and perturbs heterochromatin organization (Jankovics et al. 2018; Benner et al. 2019).); tethering and FRAP experiments show that Sov promotes HP1a recruitment to chromatin and cooperates with HP1a in spreading (Jankovics et al. 2018). Sov also links sequence-specific transposon recognition to this machinery: in the nuclear piRNA pathway, Piwi-dependent recruitment of SFiNX leads to SUMOylation of Panoramix, which promotes direct Sov binding, and disrupting this interaction reduces H3K9me3 and derepresses Piwi-targeted transposons (Andreev et al. 2022). Because Sov also acts outside the piRNA pathway, it appears to be a general heterochromatin effector that several upstream targeting pathways can engage.

These three factors sit within the same biochemical network. (Alekseyenko et al. 2014) recovered both dADD1 and *CG14438*/Sov among previously uncharacterized HP1a-associated proteins, and the dADD1 purification recovered Bon as a prominent interactor, leading to the proposal that dADD1 bridges Bon and HP1a; no direct Bon–HP1a interaction was detected. These data do not establish a single stable complex, but they place all three within one HP1a interaction network that our phenotypes implicate in the narrow developmental window when embryonic heterochromatin is assembled. A simple working model is that these components act at distinct but connected steps: sequence-specific mechanisms identify individual repetitive loci, Sov couples piRNA-guided targeting to the general machinery, ADD1 reads and reinforces locally methylated chromatin, Bon scaffolds additional repressive activity, and feedback between H3K9 methylation and HP1a amplifies these local events into broad domains. Our peak data fit this model: after depletion of Bon, ADD1 or Sov, focal enrichment remains at many control-defined peak centers while the surrounding H3K9e3 signal is reduced and the remaining peaks are narrower. This suggests that nucleation can still occur in these knockdowns but that stabilization or spreading of heterochromatin is compromised.

Several limitations should be borne in mind. We did not measure knockdown efficiency for each shRNA line, so genes that scored negative cannot be regarded as excluded: a negative result may reflect incomplete depletion, persistence of maternal protein, or redundancy. Each gene was targeted with a single shRNA, so off-target effects cannot be excluded. Finally, *sov, bon* and *HP1a* have known roles in oogenesis, so a contribution from altered maternal provisioning cannot be excluded. Whether the resulting chromatin defect is sufficient to derepress transposable elements remains to be determined.

More broadly, our results suggest that organizational principles of heterochromatin assembly are conserved even where the targeting systems differ. *Drosophila* lacks the vertebrate expansion of KRAB zinc-finger proteins, Bon is not a one-to-one KAP1 ortholog, and ATRX functions are divided among separate fly proteins, so these pathways are not mechanistically identical. Nevertheless, our results support a conserved architecture in which sequence recognition is coupled to chromatin readers, scaffolds and HP1-associated factors that convert local H3K9me3 signals into stable domains. Early Drosophila embryogenesis offers a tractable window in which to define the order of heterochromatin recruitment, the direct interactions involved, and which upstream targeting mechanisms engage this machinery at different classes of repetitive sequence.

## Materials and Methods

### Fly stocks and maternal RNAi

We screened 24 genes whose products are maternally deposited in the egg. Candidates included established heterochromatin regulators such as *piwi* and *HP1a*, putative HP1a interactors or regulators, and sequence-specific DNA-binding proteins predicted to recognize repetitive DNA. Gene-specific UAS short hairpin RNA (shRNA) lines came from the Transgenic RNAi Project collection at the Bloomington Drosophila Stock Center (**Table S1**). We maintained *Drosophila melanogaster* stocks on cornmeal medium and set up crosses between age-matched adults at 25 °C.

To express each shRNA in the maternal germline, we crossed virgin UAS-shRNA females to males carrying the *nanos*-GAL4 driver (**Fig. 2A**). We mated virgin F_1_ daughters carrying both transgenes to wild-type Canton-S males and collected their embryos. Controls included embryos from Canton-S females, and females carrying the *nanos*-GAL4 driver alone.

### Embryo staging

Each collection cage contained approximately 200 adults from the final cross. After two clearing lays each day, we collected eggs on molasses–agar plates for 30 min. We aged the plates for 60 min for stage 4 collections and 100 min for stage 5 collections. We hand-sorted embryos under a dissecting microscope, using nuclear density, blastoderm morphology, and the extent of cellularization to select Bownes stage 4 embryos (syncytial blastoderm, nuclear cycles 11–13) or stage 5 embryos (cellular blastoderm, nuclear cycle 14). We excluded embryos outside the target stage or with abnormal morphology and flash-froze selected embryos individually in liquid nitrogen. Note that only few embryos from *piwi*-depleted mothers reached cellularization, and we included some with abnormal morphology in our sample.

We screened all 24 maternal knockdowns at stage 5. Stage 4 samples included Canton-S and *nanos*-GAL4 controls and the *piwi* and *HP1a* knockdowns (**Figs. 1A and 2B**). We processed three individual embryos per knockdown at each stage assayed and prepared one ChIP library and one matched input library from each embryo.

### Single-embryo native chromatin immunoprecipitation

We profiled chromatin from individual unfixed embryos by ultra-low-input native chromatin immunoprecipitation (ChIP), adapting the protocol of (Brind’Amour et al. 2015). We homogenized each embryo with a 20-μL pipette tip and resuspended the homogenate in Nuclei EZ lysis buffer (Sigma-Aldrich, N3408) supplemented with protease inhibitor cocktail (Roche, 4693132001). After centrifugation at 500 × *g* at 4 °C, we removed half the supernatant and digested the chromatin with micrococcal nuclease (2 U/μL final) for 7.5 min at 22 °C. We stopped digestion by adding 11 μL of 0.1 M EDTA.

To compare enrichment across embryos, we included an internal chromatin spike-in following (Bonhoure et al. 2014) and (Wei et al. 2021). The spike-in consisted of chromatin from stage 7 embryos of *D. miranda* (MSH22) or *D. albomicans* (15112-1751.03), digested along with the experimental samples. We added 2 μL of spike-in chromatin to each *D. melanogaster* sample then digested the combined sample. We then brought the volume of the digested chromatin to 400 μL with ChIP buffer (20 mM Tris–HCl at pH 8.0, 2 mM EDTA, 150 mM NaCl, 0.1% Triton X-100, and 1× protease inhibitor cocktail). We reserved 40 μL as input and used the remaining 360 μL for immunoprecipitation. For each pull-down, we incubated 0.25 μg of anti-H3K9me3 (Diagenode, C15410056) with Dynabeads (Thermo Fisher Scientific, 10002D) for 3 h, then incubated the antibody-bound beads with chromatin overnight.

### DNA purification, library preparation, and sequencing

We extracted DNA from the ChIP and input fractions with phenol–chloroform in MaXtract High Density tubes (Qiagen, 129046), precipitated it with ethanol, and resuspended it in 30 μL of nuclease-free water. We purified the DNA with 60 μL of AMPure XP beads (2× sample volume) and eluted it in 10 μL of nuclease-free water. We prepared indexed libraries with the SMARTer ThruPLEX DNA-Seq kit (Takara Bio, R400674). We measured library concentrations with the Qubit dsDNA HS assay (Thermo Fisher Scientific, Q32854) and assessed fragment sizes with the Bioanalyzer High Sensitivity DNA assay (Agilent, 5067-4626). The UC Berkeley Functional Genomics Laboratory performed qPCR as an additional library quality check. The Vincent J. Coates Genomics Sequencing Laboratory at UC Berkeley sequenced the pooled libraries in paired-end mode on an Illumina NovaSeq X (2×150-bp) or HiSeq4000 (2×100-bp).

### Read alignment and repeat quantification

We used Trim Galore (Krueger 2026) with --illumina --paired to trim adapters from paired-end reads. For each library, we aligned reads with BWA-MEM at default settings (Li and Durbin 2009) to a combined reference containing the *D. melanogaster* BDGP Release 6 assembly and the corresponding spike-in genome. For *D. albomicans*, we used the assembly described by (Mai et al. 2020), and for *D. miranda* we used the assembly from (Mahajan et al. 2018). We ran alignments with GNU Parallel (Tange 2011). A custom Perl script assigned alignments to species by mapping quality and discarded reads of ambiguous species origin. We coordinate-sorted the species-specific alignments with SAMtools (Li et al. 2009) and counted alignments in 10-kb and 20-kb genomic windows with BEDTools (Quinlan and Hall 2010) using coverage -counts -sorted.

We annotated repeats in the *D. melanogaster* assembly with RepeatMasker (Smit et al. 2013), specifying the transposable element (TE) consensus library of (Ashburner et al. 2021) with -lib and using the sensitive search setting (-s). For each ChIP and input library, we counted paired-end fragments against these annotations by TE family with featureCounts (Liao et al. 2014). The counting options allowed fractional assignment of reported multimapping fragments and fragments overlapping multiple features (-p --countReadPairs -M -O --fraction).

### H3K9me3 enrichment and spike-in normalization

To scale each *D. melanogaster* library, we calculated mean coverage in 100-kb autosomal windows and took the median across windows. For an interval with ChIP count *C* and matched input count *I*, we divided each count by its library-specific median autosomal coverage (*M*_*C*_ and *M*_*I*_, respectively). We added 0.01 to each scaled count and calculated H3K9me3 enrichment (*E*) as the ratio of ChIP to input.

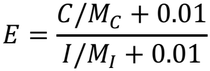

For each spike-in genome, we calculated ChIP-to-input enrichment in 10-kb windows after scaling ChIP and input counts by their respective median coverages. We constructed a reference profile by averaging spike-in enrichment across samples at corresponding genomic windows. For each embryo, we matched quantiles of its spike-in enrichment distribution to those of the reference and applied the resulting quantile-specific correction to enrichment in the paired *D. melanogaster* sample (Wei et al. 2021). For the chromosome profiles in Fig. 3A, we summarized *D. melanogaster* enrichment in 20-kb windows.

### Statistical analysis of maternal knockdown effects

For each genomic window, we tested for differences in spike-in-normalized H3K9me3 enrichment among genotypes by analysis of variance in R. Models were fitted with aov and included genotype, embryo sex, and median coverage of the ChIP and input libraries. Embryo sex was assigned from relative X/Y-chromosome and autosomal input coverage. We controlled the false discovery rate across windows for the genotype test and retained windows with an adjusted P < 0.01. For those windows, we extracted the genotype coefficients and hierarchically clustered the resulting matrix by genomic window and genotype-stage combination (**Fig. 2B**).

We plotted the *P* value for each window at its chromosomal position (**Fig. 2C**) and compared gene and repeat density among the four clusters of significant windows and the remaining windows (Fig. 2D,E). We also compared knockdown effects across individual TE families by hierarchical clustering (Fig. 2F). For the stage 5 controls and representative knockdowns, we summarized the distribution of H3K9me3 enrichment across TE families within each genotype (Fig. 3B).

### H3K9me3 peak calling and peak-centered profiles

We called H3K9me3 peaks separately for each genotype and developmental stage with the MACS3 callpeak command (Doherty et al. 2026). Each peak call used all replicate ChIP BAM files for that group as treatment and their matched input BAM files as controls. We used paired-end fragment mode (-f BAMPE), an effective genome size of 1.3 × 10^8^ bp (-g 1.3e8), summit calling (--call-summits), and a q-value cutoff of 0.05. We calculated peak width in base pairs as the end coordinate minus the start coordinate in the narrowPeak output.

We used peaks called in stage 4 and stage 5 *nanos*-GAL4 controls as separate reference sets to compare H3K9me3 profiles across development in Canton-S and *nanos*-GAL4 embryos (**Fig. 1B,C**). For the stage 5 knockdown comparisons, we aligned all profiles to the same stage 5 *nanos*-GAL4 peak centers and plotted enrichment in the flanking sequence (**Fig. 4A**). We grouped reference peaks by overlap with TEs, genes, or other sequence and calculated a mean profile for each group. For peaks called separately in each genotype, we tabulated counts by feature class (DNA transposons, LINEs, LTR retrotransposons, satellites, genes, and intergenic regions) and compared peak-width distributions, using the median width of stage 4 *nanos*-GAL4 peaks as a reference (**Fig. 4B,C**).

## Data availability

Sequencing data generated in this study have been deposited in NCBI under accession PRJNA1536651. Analysis code is available at https://github.com/caroluscha/maternal-heterochromatin-factors-KD.

## Acknowledgments

We thank the Bloomington Drosophila Stock Center for fly stocks, the UC Berkeley Functional Genomics Laboratory for library quality control, and the Vincent J. Coates Genomics Sequencing Laboratory at UC Berkeley for sequencing.

## Author contributions

K.W. and D.B. designed the study. C.C. performed the experiments. C.C. and K.W. analyzed the data. C.C., K.W. and D.B. wrote the manuscript. During the preparation of this manuscript, the authors used ChatGPT to improve readability and clarity. After using this tool, the authors reviewed and edited the content as needed and take full responsibility for the content of the publication.

---

**Table S1.** Strains used in this study. All flies were obtained from the Bloomington Drosophila Stock Center.

| Genotype | Stock Number | Stock Center |
|---|---|---|
| UAS-shRNA-*piwi* | BL57819 | Bloomington Drosophila Stock Center |
| UAS-shRNA-*HP1a* | BL36792 | Bloomington Drosophila Stock Center |
| UAS-shRNA-*Orc2* | BL43215 | Bloomington Drosophila Stock Center |
| UAS-shRNA-*CG2127* | BL61840 | Bloomington Drosophila Stock Center |
| UAS-shRNA-*fl(2)* | BL55674 | Bloomington Drosophila Stock Center |
| UAS-shRNA-*CG12769* | BL26769 | Bloomington Drosophila Stock Center |
| UAS-shRNA-*TopII* | BL31342 | Bloomington Drosophila Stock Center |
| UAS-shRNA-*G9a* | BL31630 | Bloomington Drosophila Stock Center |
| UAS-shRNA-*Trl* | BL41582 | Bloomington Drosophila Stock Center |
| UAS-shRNA-*Ago2* | BL34799 | Bloomington Drosophila Stock Center |
| UAS-shRNA-*egg* | BL31352 | Bloomington Drosophila Stock Center |
| UAS-shRNA-*Dl* | BL33655 | Bloomington Drosophila Stock Center |
| UAS-shRNA-*Blank* | BL33667 | Bloomington Drosophila Stock Center |
| UAS-shRNA-*Hnf4* | BL29375 | Bloomington Drosophila Stock Center |
| UAS-shRNA-*Chn* | BL26779 | Bloomington Drosophila Stock Center |
| UAS-shRNA-*Adar* | BL28311 | Bloomington Drosophila Stock Center |
| UAS-shRNA-*Fk506* | BL32348 | Bloomington Drosophila Stock Center |
| UAS-shRNA-*Crol* | BL44643 | Bloomington Drosophila Stock Center |
| UAS-shRNA-*CG12290* | BL33957 | Bloomington Drosophila Stock Center |
| UAS-shRNA-*MTA-like* | BL33745 | Bloomington Drosophila Stock Center |
| UAS-shRNA-*jmu* | BL35438 | Bloomington Drosophila Stock Center |
| UAS-shRNA-*ADD1* | BL27065 | Bloomington Drosophila Stock Center |
| UAS-shRNA-*bon* | BL27047 | Bloomington Drosophila Stock Center |
| UAS-shRNA-*sov* (*CG14438*) | BL57558 | Bloomington Drosophila Stock Center |
| nos-Gal4 | BL64308 | Bloomington Drosophila Stock Center |
| Canton-S | BL64349 | Bloomington Drosophila Stock Center |

